# Diglucosyldiacylglycerol metabolism contributes to daptomycin resistance in *Staphylococcus aureus*

**DOI:** 10.64898/2026.12.07.771845

**Authors:** Ryogo Yamamoto, Kazuya Ishikawa, Kazuyuki Furuta, Takaaki Miyaji, Shin-Ichi Miyoshi, Chikara Kaito

## Abstract

Daptomycin (DAP) is a cyclic lipopeptide antibiotic that disrupts bacterial membrane function in a phosphatidylglycerol (PG)-dependent manner. DAP-resistant pathogens, including *Staphylococcus aureus*, pose a clinical challenge. We previously demonstrated that overexpression of the diglucosyldiacylglycerol (Glc₂DAG) synthase UgtP confers DAP resistance in *Bacillus subtilis* by reducing PG levels. Here, we investigated the relationship between Glc₂DAG synthesis and DAP resistance in *S. aureus*. Overexpression of YpfP, an ortholog of UgtP, increased Glc₂DAG levels but did not enhance DAP resistance. Co-overexpression of YpfP and the glycolipid flippase LtaA increased both Glc₂DAG levels and DAP resistance. The enhanced resistance was accompanied by decreased lipoteichoic acid (LTA) levels, whereas PG levels remained unchanged. Co-overexpression of YpfP and LtaA also enhanced DAP resistance in a mutant lacking the LTA synthase LtaS, indicating that LTA synthesis is dispensable for this resistance phenotype. Liposomes reconstituted from lipids of cells co-overexpressing YpfP and LtaA exhibited reduced DAP-induced membrane permeabilization compared with those prepared from control cells. To explore resistance mechanisms independent of MprF, which contributes to DAP resistance through PG lysinylation, we selected DAP-resistant mutants from an *mprF*-deficient strain. Multiple mutants exhibited increased Glc₂DAG levels, and some harbored mutations in the *ypfP* locus. Among these mutants and their parental strain, Glc₂DAG levels positively correlated with colony-forming ability on DAP-containing agar. These findings suggest that regulation of Glc₂DAG synthesis and membrane distribution contributes to DAP resistance through a mechanism involving reduced membrane permeabilization.

**IMPORTANCE:** Daptomycin is an important antibiotic for treating serious infections caused by Gram-positive bacteria, including methicillin-resistant *Staphylococcus aureus*. The emergence of resistant strains threatens its clinical effectiveness, making it important to understand the underlying resistance mechanisms. Here, we show that increased levels of the membrane glycolipid diglucosyldiacylglycerol, together with overproduction of the glycolipid transporter LtaA, enhance daptomycin resistance in *S. aureus*. This effect occurs without significant changes in major membrane phospholipid levels and does not require lipoteichoic acid synthesis. Moreover, liposomes prepared from the lipids of cells co-overproducing the glycolipid synthase and LtaA exhibit reduced daptomycin-induced membrane permeabilization. Resistant mutants obtained through experimental evolution also exhibit increased diglucosyldiacylglycerol levels, which correlate with colony-forming ability on daptomycin-containing agar. These findings reveal an important role of bacterial glycolipid metabolism in antibiotic resistance and expand our understanding of how membrane lipid organization influences susceptibility to daptomycin.

## INTRODUCTION

*Staphylococcus aureus,* particularly methicillin-resistant *S. aureus* (MRSA), is a major antibiotic-resistant pathogen worldwide and causes severe infections (1). The mortality rate associated with *S. aureus* bloodstream infections exceeds 20% (2). Daptomycin (DAP) is a cyclic lipopeptide antibiotic used to treat serious MRSA infections, including bacteremia and infective endocarditis (3). DAP binds to the bacterial cytoplasmic membrane through calcium (Ca²⁺)-dependent interactions with the anionic phospholipid phosphatidylglycerol (PG) (4, 5). Its bactericidal activity involves disruption of membrane functions, including membrane depolarization (6) and increased membrane permeability (7). Although the precise mechanism of action of DAP remains incompletely understood (3, 8), DAP has also been proposed to inhibit cell wall synthesis by forming a complex with lipid II, a precursor of peptidoglycan (5). The emergence of *S. aureus* strains with reduced susceptibility to DAP highlights the importance of elucidating the underlying resistance mechanisms (9).

Alterations in membrane lipid composition and cell surface properties contribute to DAP resistance in *S. aureus* (10). One of the best-characterized resistance mechanisms involves gain-of-function mutations in *mprF* (11). MprF catalyzes the lysinylation of PG to produce positively charged lysyl-phosphatidylglycerol (Lys-PG) and translocates Lys-PG to the outer leaflet of the cytoplasmic membrane (12). Gain-of-function mutations in *mprF* alter membrane lipid distribution and cell surface properties, resulting in reduced susceptibility to DAP (13). Mutations in *pgsA*, which is involved in PG synthesis, *cls*, which encodes cardiolipin synthase, and genes associated with the WalKR two-component regulatory system, which controls cell wall homeostasis, have also been implicated in DAP resistance (9, 14). These findings indicate that alterations in membrane lipid composition and cell envelope architecture play important roles in the acquisition of DAP resistance.

In addition to phospholipids such as PG and cardiolipin, the cytoplasmic membrane of *S. aureus* contains the glycolipid diglucosyldiacylglycerol (Glc₂DAG). Glc₂DAG is synthesized from diacylglycerol and UDP-glucose by the glycolipid synthase YpfP (15) and translocated from the inner to the outer leaflet of the cytoplasmic membrane by the glycolipid flippase LtaA (16, 17). In the outer leaflet, Glc₂DAG serves as a membrane anchor for the glycerol phosphate polymer of lipoteichoic acid (LTA) synthesized by the LTA synthase LtaS (18, 19). LTA is a major cell envelope component of Gram-positive bacteria and plays important roles in cell envelope homeostasis and cell division (19, 20). We previously reported that overexpression of UgtP, the ortholog of *S. aureus* YpfP, increases Glc₂DAG levels, decreases PG levels, and enhances DAP resistance in the Gram-positive model bacterium *Bacillus subtilis* (21). Previous transposon sequencing studies in *S. aureus* demonstrated that disruption of *ltaA* increases susceptibility to DAP and that transposon insertions in *ypfP* are underrepresented in the presence of DAP (22). However, whether increased Glc₂DAG levels confer DAP resistance in *S. aureus* remains unclear. Furthermore, it is unknown whether such resistance involves a reduction in PG levels or depends on LtaA-mediated translocation of Glc₂DAG.

In this study, we investigated the roles of Glc₂DAG synthesis and membrane distribution in DAP resistance in *S. aureus*. We examined the effects of individual and combined overexpression of YpfP and LtaA on DAP susceptibility, membrane lipid composition, and LTA levels. We also examined DAP-induced membrane permeabilization using liposomes reconstituted from bacterial lipids. To explore resistance mechanisms independent of MprF, we further selected DAP-resistant mutants from an *mprF*-deficient strain.

## RESULTS

### Co-overexpression of YpfP and LtaA enhances daptomycin resistance in *Staphylococcus aureus*

To investigate the contribution of Glc₂DAG metabolism to DAP resistance in *S. aureus*, we focused on two proteins involved in Glc₂DAG synthesis and membrane distribution, YpfP and LtaA, respectively (**Fig. 1A**). We examined DAP susceptibility in *S. aureus* RN4220 strains overexpressing YpfP alone, LtaA alone, or both proteins. In the presence of DAP, overexpression of either YpfP or LtaA alone did not significantly affect colony-forming ability compared with that of the empty-vector control strain. In contrast, co-overexpression of YpfP and LtaA significantly increased colony-forming ability (**Fig. 1B**). In the absence of DAP, all overexpression strains exhibited colony-forming ability comparable to that of the empty-vector control strain (**Fig. 1B**).

**FIG 1.**
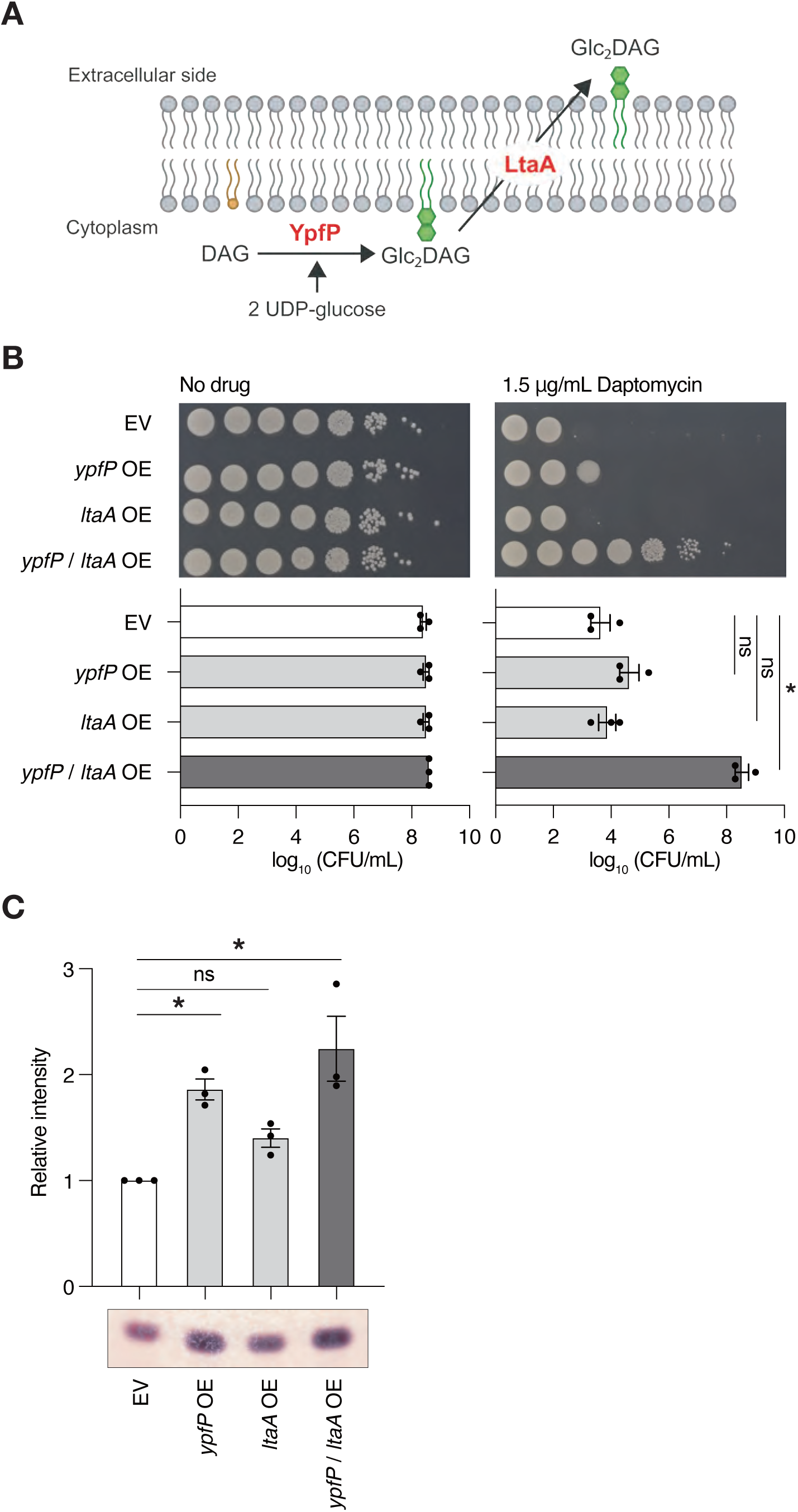
Co-overexpression of YpfP and LtaA enhances daptomycin resistance in *S. aureus*. (A) Schematic representation of the biosynthesis and transport of diglucosyldiacylglycerol (Glc₂DAG) in *S. aureus*. The glycolipid synthase YpfP synthesizes Glc₂DAG by adding two glucose residues from UDP-glucose to diacylglycerol (DAG). Glc₂DAG is subsequently translocated from the inner to the outer leaflet of the cytoplasmic membrane by the glycolipid flippase LtaA. (B) Daptomycin (DAP) susceptibility of the wild-type (WT) *S. aureus* RN4220 strain harboring the empty vector pHY300 (EV) and strains overexpressing *ypfP* (*ypfP* OE), *ltaA* (*ltaA* OE), or both *ypfP* and *ltaA* (*ypfP*/*ltaA* OE). Overnight cultures of each strain were serially diluted 10-fold and spotted onto LB agar plates with or without 1.5 µg/mL DAP, followed by overnight incubation at 37°C. CFU per milliliter were calculated from the number of colonies formed and are presented as log₁₀(CFU/mL) (lower panel). Data are presented as means ± standard errors (SEs) from three independent experiments. Statistical significance was assessed by one-way analysis of variance (ANOVA) followed by Dunnett’s multiple-comparison test with the EV strain as the control. *, *P* < 0.05; ns, not significant. (C) Glc₂DAG levels in the strains shown in panel B. Total lipids extracted from each strain were analyzed by thin-layer chromatography (TLC), and the intensities of the Glc₂DAG bands were quantified. Relative Glc₂DAG levels were calculated by setting the value for the EV strain to 1. Data are presented as means ± SEs from three independent experiments. Statistical significance was assessed by one-way ANOVA followed by Dunnett’s multiple-comparison test with the EV strain as the control. *, *P* < 0.05; ns, not significant.

We next examined Glc₂DAG levels in each overexpression strain by thin-layer chromatography (TLC). Glc₂DAG levels were increased in strains overexpressing YpfP alone or both YpfP and LtaA compared with the empty-vector control strain. In contrast, overexpression of LtaA alone did not significantly increase Glc₂DAG levels (**Fig. 1C**).

We further examined whether co-overexpression of YpfP and LtaA enhanced DAP resistance in other *S. aureus* strains. In all three strains examined (NCTC8325-4, Newman, and FPR3757), co-overexpression of YpfP and LtaA significantly increased colony-forming ability in the presence of DAP, whereas overexpression of either YpfP or LtaA alone did not significantly enhance DAP resistance (**Fig. S1**). Taken together, these results suggest that although overexpression of YpfP alone increases Glc₂DAG levels in *S. aureus*, concomitant overexpression of LtaA is important for enhancing DAP resistance.

### The increase in resistance conferred by co-overexpression of YpfP and LtaA is specific to DAP

We examined whether overexpression of YpfP and LtaA also affects susceptibility to antimicrobial agents other than DAP. Susceptibility to the protein synthesis inhibitors chloramphenicol and gentamicin, the DNA replication inhibitor levofloxacin, the cell wall synthesis inhibitor vancomycin, the RNA synthesis inhibitor rifampicin, and the surfactant hexadecyltrimethylammonium bromide (CTAB) was evaluated by assessing colony-forming ability on agar plates. Strains overexpressing YpfP alone, LtaA alone, or both YpfP and LtaA exhibited colony-forming ability comparable to that of the empty-vector control strain in the presence of these antibiotics or CTAB (**Fig. S2**). These results suggest that the increase in resistance conferred by co-overexpression of YpfP and LtaA is specific to DAP among the agents tested.

### Overexpression of YpfP and LtaA does not significantly affect cytochrome c binding

A reduction in negative cell surface charge, which decreases DAP binding to bacterial cells, has been reported as a mechanism of DAP resistance (23). To examine whether overexpression of YpfP and LtaA affects cell surface charge, we measured the binding of positively charged cytochrome c to bacterial cells. The amounts of cytochrome c bound to cells overexpressing YpfP alone, LtaA alone, or both YpfP and LtaA did not differ significantly from that bound to the empty-vector control cells (**Fig. S3**). These results suggest that the increase in DAP resistance conferred by co-overexpression of YpfP and LtaA is not accompanied by detectable changes in cell surface charge.

### Overexpression of YpfP and LtaA does not significantly alter the levels of major membrane phospholipids

The metabolic pathway from Glc₂DAG synthesis to lipoteichoic acid (LTA) synthesis in *S. aureus* is illustrated in **Fig. 2A** (15, 17, 18). Reduced binding of DAP to the membrane due to decreased phosphatidylglycerol (PG) levels and alterations in membrane surface charge through MprF-mediated lysinylation of PG (12) have been reported as mechanisms of DAP resistance. Mutations in cardiolipin (CL) synthase have also been associated with DAP resistance (24). We therefore examined whether overexpression of YpfP and LtaA affects membrane phospholipid composition. Total lipids were extracted from each overexpression strain, and the levels of PG, lysyl-phosphatidylglycerol (Lys-PG), and CL were compared by TLC (**Fig. 2B**). The levels of PG, Lys-PG, and CL in strains overexpressing YpfP alone, LtaA alone, or both YpfP and LtaA did not differ significantly from those in the empty-vector control strain (**Fig. 2C**). These results suggest that the increase in DAP resistance conferred by co-overexpression of YpfP and LtaA is not accompanied by detectable changes in the levels of PG, Lys-PG, or CL.

**FIG 2.**
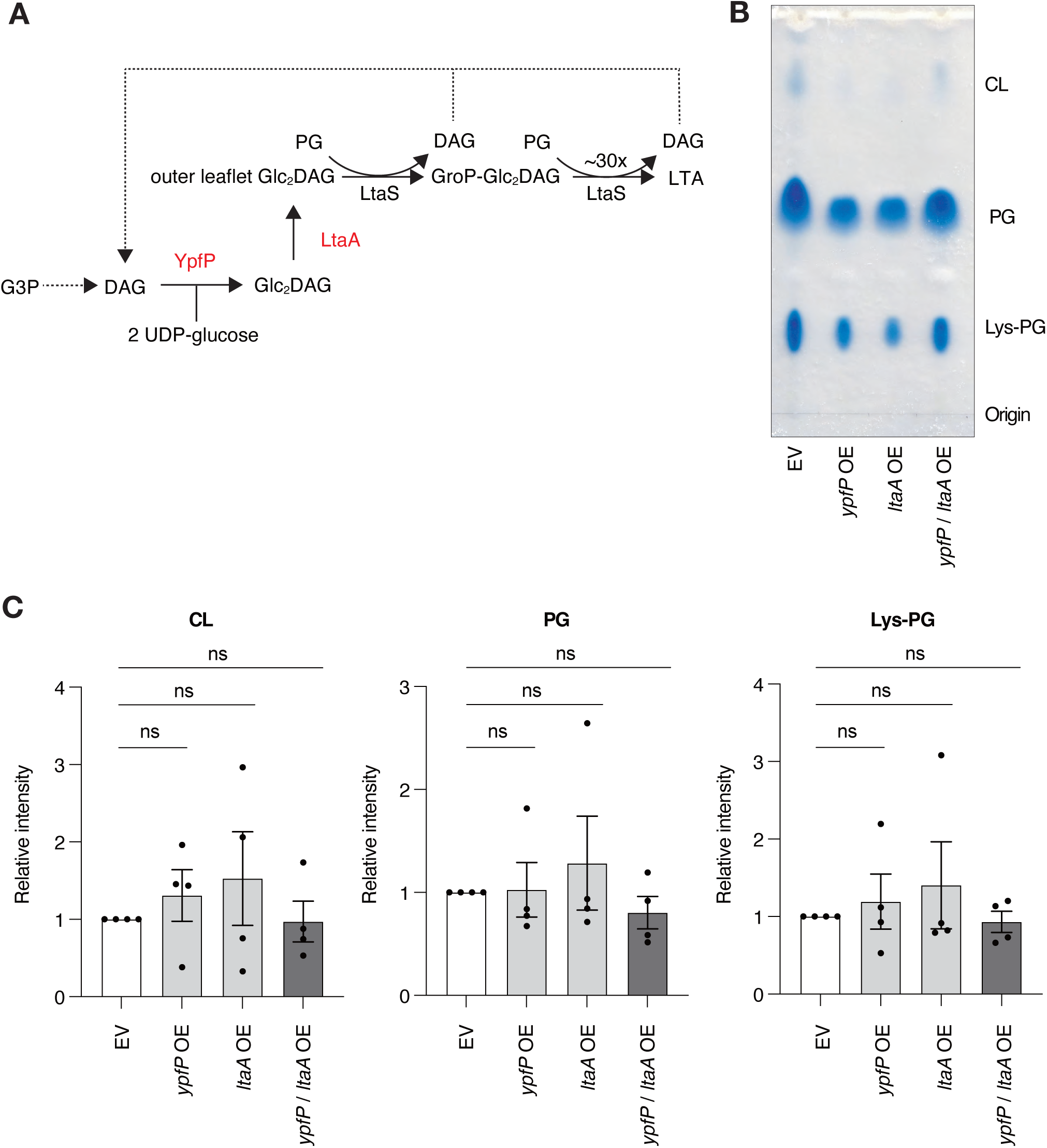
Overexpression of YpfP and LtaA does not significantly alter the levels of major membrane phospholipids. (A) Schematic representation of the Glc₂DAG and lipoteichoic acid (LTA) biosynthetic pathways in *S. aureus*. YpfP synthesizes Glc₂DAG from DAG using two molecules of UDP-glucose, and LtaA translocates Glc₂DAG from the inner to the outer leaflet of the cytoplasmic membrane. Glc₂DAG in the outer leaflet serves as a membrane anchor for LTA. The LTA synthase LtaS synthesizes and elongates the glycerol phosphate chain of LTA using phosphatidylglycerol (PG) as a glycerol phosphate donor. G3P, glycerol-3-phosphate; DAG, diacylglycerol; GroP, glycerol phosphate. (B) TLC analysis of membrane phospholipids in the EV, *ypfP* OE, *ltaA* OE, and *ypfP*/*ltaA* OE strains of *S. aureus* RN4220. Total lipids were extracted from overnight cultures of each strain and separated by TLC. CL, cardiolipin; PG, phosphatidylglycerol; Lys-PG, lysyl-phosphatidylglycerol. (C) Quantification of the intensities of the CL, PG, and Lys-PG bands detected in panel B. Relative phospholipid levels were calculated by setting the corresponding values for the EV strain to 1. Data are presented as means ± SEs from four independent experiments. Statistical significance was assessed by one-way ANOVA followed by Dunnett’s multiple-comparison test with the EV strain as the control. ns, not significant.

### Co-overexpression of YpfP and LtaA enhances DAP resistance independently of LTA synthesis

Glc₂DAG is a glycolipid that serves as a membrane anchor for LTA (15). We therefore examined whether overexpression of YpfP and LtaA affects LTA levels. Analysis of LTA extracted from bacterial cells revealed that LTA levels were reduced in strains overexpressing YpfP alone, LtaA alone, or both YpfP and LtaA compared with the empty-vector control strain (**Fig. 3A**). The reduction in LTA levels was particularly pronounced in the strain co-overexpressing YpfP and LtaA (**Fig. 3A**).

**FIG 3.**
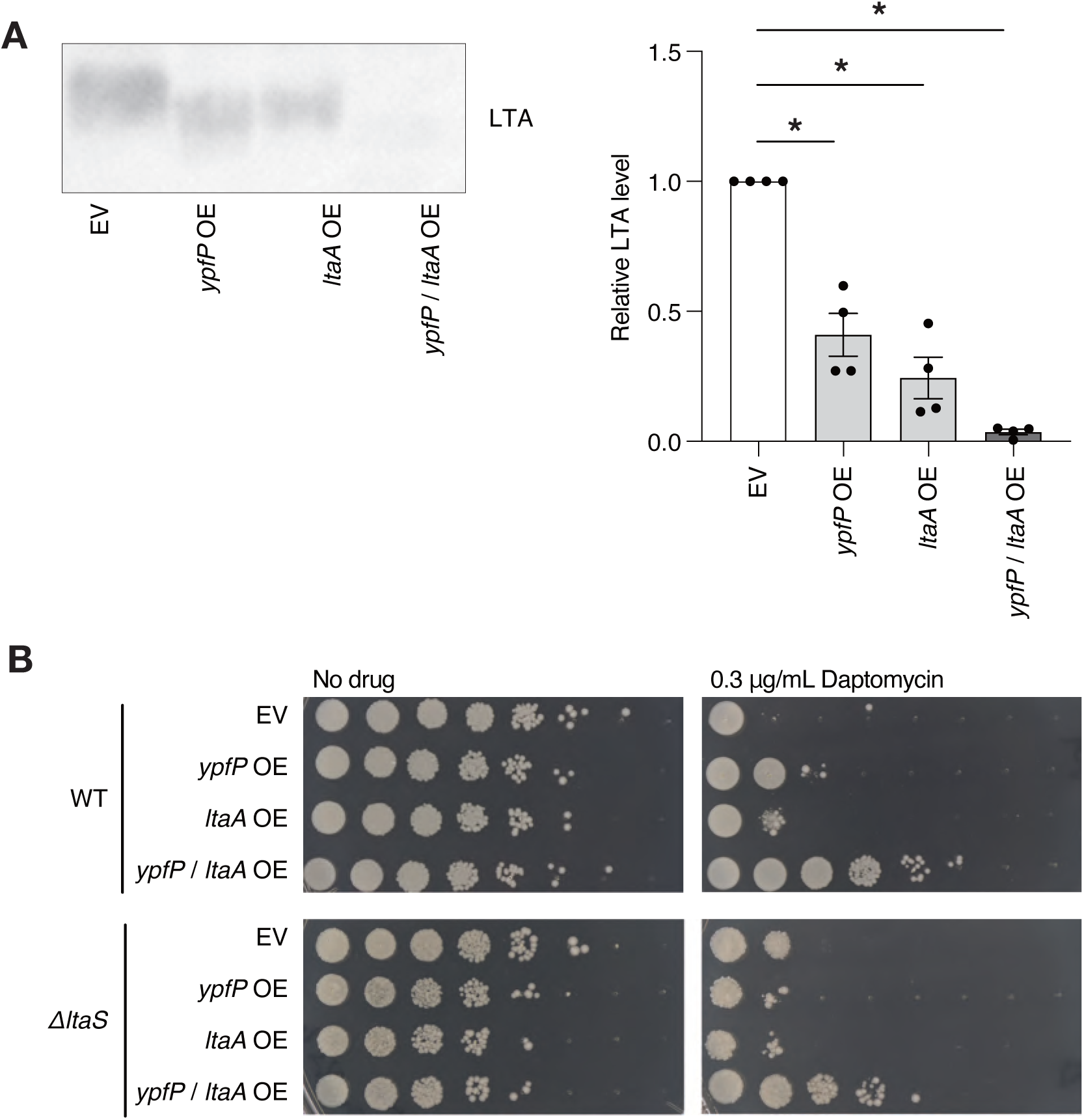
LTA synthesis is not required for the enhancement of DAP resistance by co-overexpression of YpfP and LtaA. (A) Effects of YpfP and LtaA overexpression on LTA levels. LTA was extracted from overnight cultures of the EV, *ypfP* OE, *ltaA* OE, and *ypfP*/*ltaA* OE strains of *S. aureus* RN4220 and detected by immunoblotting using an anti-LTA antibody. Relative LTA levels were calculated by setting the value for the EV strain to 1. Data are presented as means ± SEs from four independent experiments. Statistical significance was assessed by one-way ANOVA followed by Dunnett’s multiple-comparison test with the EV strain as the control. *, *P* < 0.05. (B) Effect of the loss of the LTA synthase LtaS on the enhancement of DAP resistance by co-overexpression of YpfP and LtaA. The EV, *ypfP* OE, *ltaA* OE, and *ypfP*/*ltaA* OE strains were constructed in the WT (RN4220) and Δ*ltaS* backgrounds. Overnight cultures of each strain were serially diluted 10-fold and spotted onto LB agar plates containing 7.5% (wt/vol) NaCl with or without 0.3 µg/mL DAP, followed by overnight incubation at 30°C.

To investigate whether the reduction in LTA levels contributes to the increase in DAP resistance conferred by co-overexpression of YpfP and LtaA, we used a mutant lacking the LTA synthase LtaS (Δ*ltaS*). Because the Δ*ltaS* mutant has been reported to grow at 30°C under high-osmolarity conditions (7.5% NaCl) (25), we performed the experiments on LB agar supplemented with 7.5% NaCl at 30°C. Even under these conditions, the Δ*ltaS* mutant exhibited slightly reduced colony-forming ability compared with the wild-type strain in the absence of DAP (**Fig. 3B**). In the wild-type background, overexpression of either YpfP or LtaA alone did not enhance DAP resistance, whereas co-overexpression of YpfP and LtaA increased colony formation in the presence of DAP (**Fig. 3B**). Similarly, in the Δ*ltaS* background, overexpression of either YpfP or LtaA alone did not enhance DAP resistance, whereas co-overexpression of both proteins increased colony formation in the presence of DAP (**Fig. 3B**). These results suggest that LTA synthesis is not required for the enhancement of DAP resistance conferred by co-overexpression of YpfP and LtaA.

### Membrane lipids from cells co-overexpressing YpfP and LtaA reduce DAP-induced membrane permeabilization

We investigated whether the increase in DAP resistance conferred by co-overexpression of YpfP and LtaA results from alterations in membrane lipids that reduce the membrane-disrupting activity of DAP. Calcein-loaded liposomes were prepared using total lipids extracted from the empty-vector control strain and the strain co-overexpressing YpfP and LtaA. Calcein leakage following DAP addition was evaluated by monitoring changes in fluorescence intensity. In liposomes reconstituted from lipids of the empty-vector control strain, calcein fluorescence intensity increased over time after DAP addition (**Fig. 4A**). In contrast, the increase in fluorescence intensity following DAP addition was markedly reduced in liposomes reconstituted from lipids of the strain co-overexpressing YpfP and LtaA (**Fig. 4A**). To determine the fluorescence intensity corresponding to maximal calcein release, separate samples of calcein-loaded liposomes were treated with sodium dodecyl sulfate (SDS). Calcein fluorescence intensity increased upon SDS addition in both types of liposomes (**Fig. 4B**). When calcein leakage induced by DAP was expressed as a percentage of that induced by SDS at the corresponding time point (defined as 100%), the percentage of calcein leakage was significantly lower in liposomes prepared from lipids of the strain co-overexpressing YpfP and LtaA than in those prepared from lipids of the empty-vector control strain (**Fig. 4C**). These results suggest that alterations in membrane lipids associated with co-overexpression of YpfP and LtaA reduce DAP-induced membrane permeabilization.

**FIG 4.**
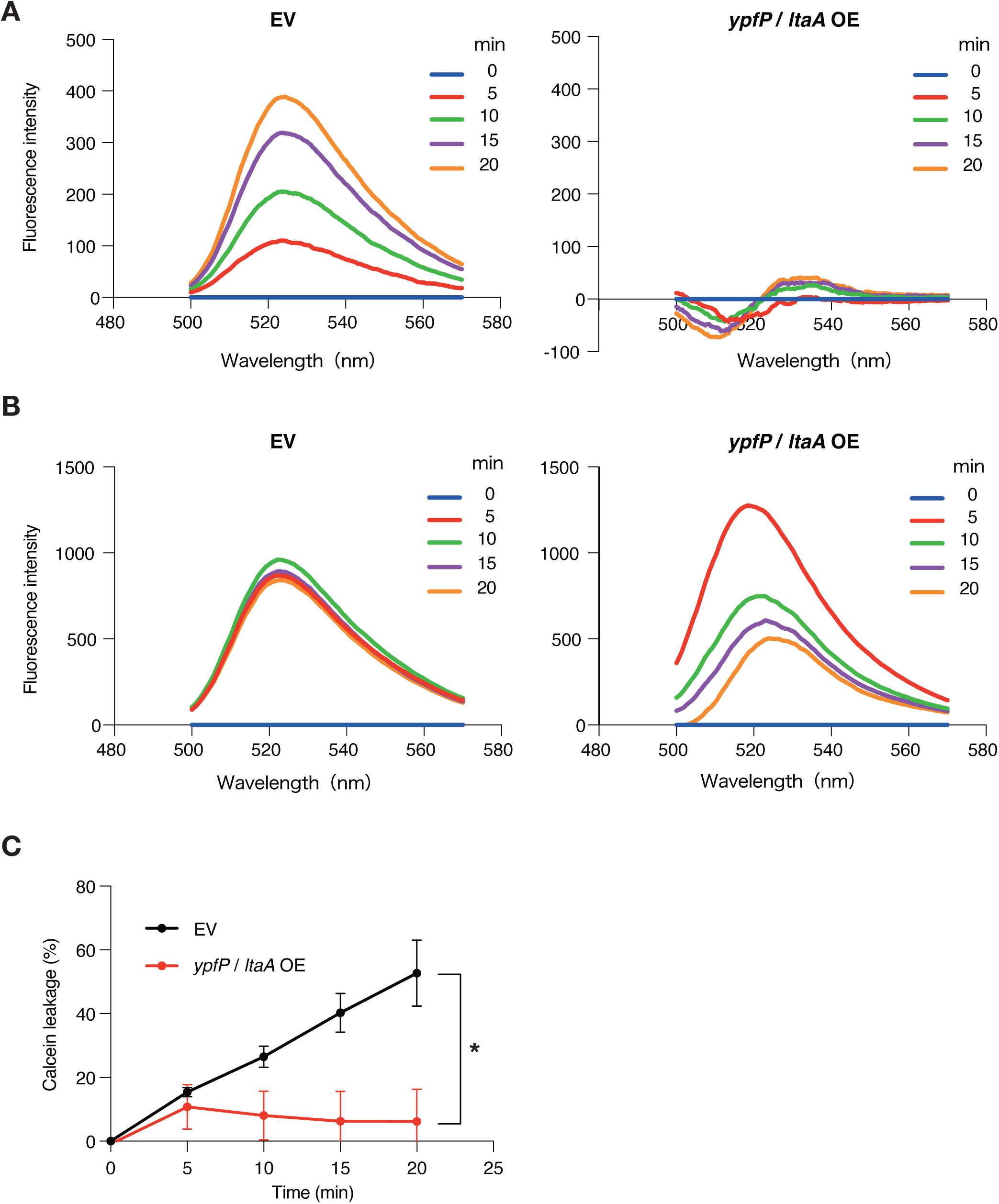
DAP-induced membrane permeabilization is reduced in liposomes reconstituted from lipids of the strain co-overexpressing YpfP and LtaA. (A) Fluorescence emission spectra of calcein-loaded liposomes prepared from total lipids extracted from the EV or *ypfP*/*ltaA* OE strain of *S. aureus* RN4220 at 0, 5, 10, 15, and 20 min after the addition of DAP (40 µg/mL). Fluorescence intensities at 0 min were subtracted as background. Each curve represents a different time point. (B) Fluorescence emission spectra of separate samples of calcein-loaded liposomes prepared from total lipids extracted from the EV or *ypfP*/*ltaA* OE strain at 0, 5, 10, 15, and 20 min after the addition of sodium dodecyl sulfate (SDS; final concentration, 1% [wt/vol]). Fluorescence intensities at 0 min were subtracted as background. Calcein release induced by SDS treatment was used as the reference for maximal calcein release. (C) Time course of calcein release from liposomes prepared from total lipids extracted from the EV or *ypfP*/*ltaA* OE strain after the addition of DAP (40 µg/mL). At each time point, calcein leakage induced by DAP was expressed as a percentage of that induced by SDS at the corresponding time point (defined as 100%). The black and red lines represent liposomes prepared from lipids of the EV and *ypfP*/*ltaA* OE strains, respectively. Data are presented as means ± SEs from three independent experiments. Statistical significance at 20 min after DAP addition was assessed using an unpaired Student’s *t* test. *, *P* < 0.05.

### Experimental evolution in the presence of DAP yields resistant mutants with increased Glc₂DAG levels

Gain-of-function mutations in *mprF* have been implicated in DAP resistance in *S. aureus* (13, 26–28). Thus, during experimental evolution of wild-type strains in the presence of DAP, mutations in *mprF* may be preferentially selected, making it difficult to identify alternative resistance pathways. To explore MprF-independent mechanisms of DAP resistance, we subjected a Δ*mprF* strain to serial passaging in the presence of DAP, with repeated rounds of ethyl methanesulfonate (EMS) mutagenesis. Twelve independent lineages were serially passaged, and after 15 to 18 passages, eight lineages (#2, #3, #7, #8, #9, #10, #11, and #12) exhibited at least a twofold increase in the DAP MIC relative to that of the parental Δ*mprF* strain (2 µg/mL) (**Fig. 5A**). TLC analysis of Glc₂DAG levels in these eight lineages revealed that all exhibited increased Glc₂DAG levels compared with the parental strain (**Fig. 5B**).

**FIG 5.**
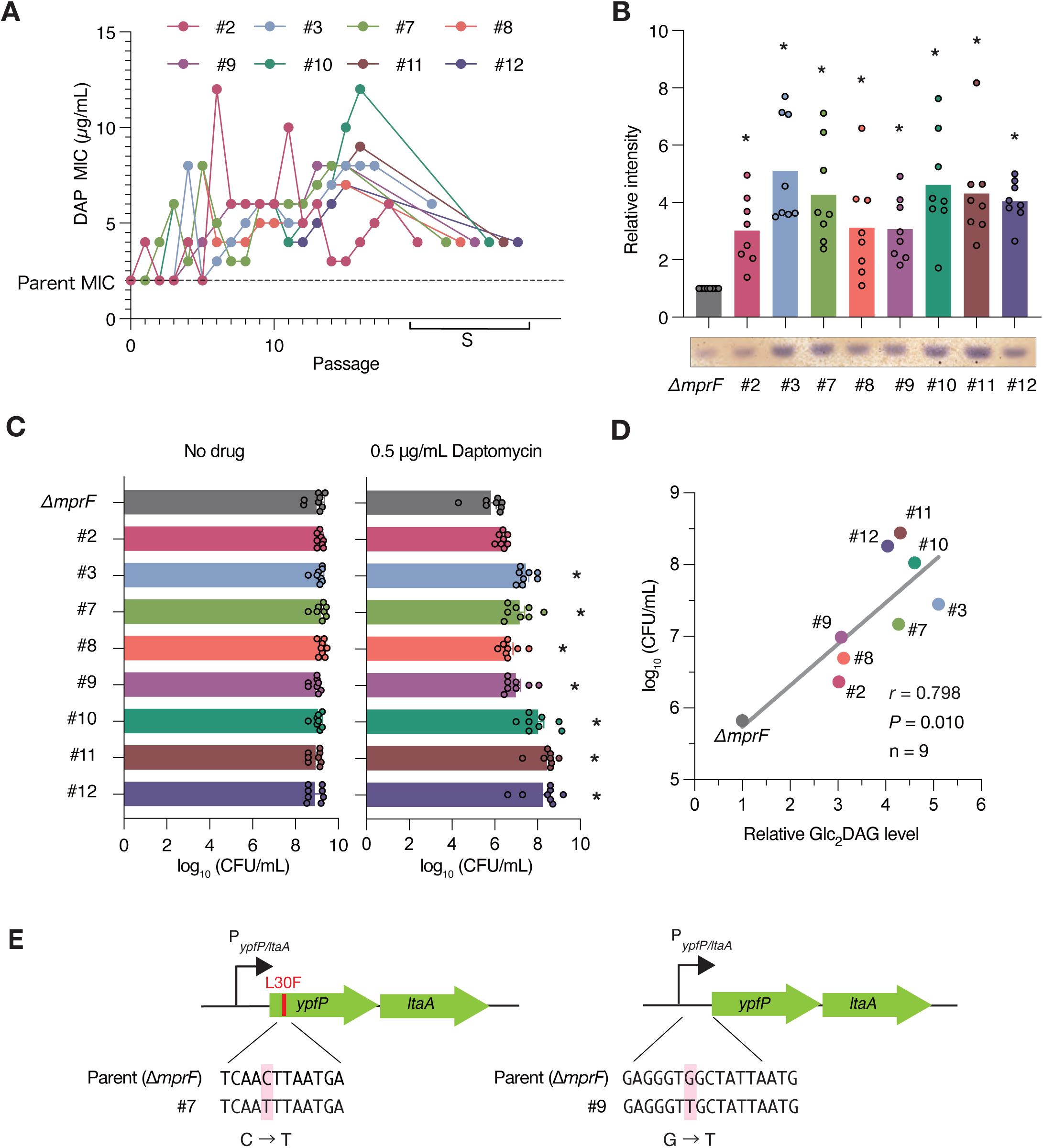
DAP-resistant mutants selected from the Δ*mprF* strain exhibit increased Glc₂DAG levels, and a subset of the mutants harbor mutations in the *ypfP* locus. (A) Experimental evolution of DAP-resistant mutants from the Δ*mprF* strain. Twelve lineages were independently serially passaged in the presence of DAP with ethyl methanesulfonate (EMS) mutagenesis. After 15 to 18 passages, eight lineages (#2, #3, #7, #8, #9, #10, #11, and #12) exhibiting DAP MICs of at least 6 µg/mL were selected. Changes in the DAP MIC of each lineage during serial passaging are shown. The horizontal and vertical axes indicate the passage number and DAP MIC, respectively. A single colony was isolated from the final culture of each selected lineage and used for subsequent analyses. The resulting isolates exhibited DAP MICs of at least 4 µg/mL. The DAP MICs of these single-colony isolates are shown at the position labeled “S” on the horizontal axis. The DAP MIC of the parental Δ*mprF* strain was 2 µg/mL. (B) Glc₂DAG levels in the eight mutants obtained in panel A. Total lipids were extracted from each strain, and Glc₂DAG was separated by TLC and quantified. Relative Glc₂DAG levels were calculated by setting the value for the parental Δ*mprF* strain to 1. Data are presented as means ± SEs from eight independent experiments. Statistical significance was assessed by one-way ANOVA followed by Dunnett’s multiple-comparison test with the parental Δ*mprF* strain as the control. *, *P* < 0.05 versus the parental Δ*mprF* strain. (C) DAP susceptibility of the parental Δ*mprF* strain and the eight mutants obtained in panel A. Overnight cultures of each strain were serially diluted 10-fold and spotted onto LB agar plates with or without 0.5 µg/mL DAP, followed by overnight incubation at 37°C. CFU per milliliter were calculated from the number of colonies formed and are presented as log₁₀(CFU/mL). Data are presented as means ± SEs from eight independent experiments. Statistical significance was assessed by one-way ANOVA followed by Dunnett’s multiple-comparison test with the parental Δ*mprF* strain as the control. *, P < 0.05 versus the parental Δ*mprF* strain. (D) Correlation between Glc₂DAG levels and colony-forming ability in the presence of DAP. The relationship between relative Glc₂DAG levels and colony-forming ability on LB agar containing 0.5 µg/mL DAP is shown for the parental Δ*mprF* strain and the eight DAP-resistant mutants obtained by experimental evolution. Glc₂DAG levels were normalized to the value for the parental strain in each experiment. Each data point represents the mean Glc₂DAG level and mean colony-forming ability obtained from eight independent experiments. The gray symbol represents the parental strain, and the colored symbols represent the individual DAP-resistant mutants. The solid red line represents the least-squares regression line. The correlation was evaluated using Pearson’s correlation analysis (n = 9). (E) Schematic representation of the *ypfP* gene region in the parental Δ*mprF* strain and DAP-resistant mutants #7 and #9. Mutant #7 harbored a C-to-T substitution at nucleotide position 88 of the *ypfP* coding sequence, resulting in an L30F amino acid substitution in YpfP. Mutant #9 harbored a G-to-T substitution 8 nucleotides upstream of the *ypfP* start codon.

We next evaluated the colony-forming ability of the resistant mutants in the presence of DAP. In the absence of DAP, all resistant mutants exhibited colony-forming ability comparable to that of the parental strain. In the presence of DAP, however, seven of the eight lineages (#3, #7, #8, #9, #10, #11, and #12) exhibited increased colony numbers compared with the parental strain (**Fig. 5C** and **Fig. S4**).

To further examine the relationship between Glc₂DAG levels and DAP resistance, we analyzed the correlation between relative Glc₂DAG levels and colony-forming ability in the presence of DAP across the parental strain and the eight resistant mutants. A positive correlation was observed between these two variables (*r* = 0.798, *P* = 0.010) (**Fig. 5D**).

To identify genetic alterations potentially responsible for the increased Glc₂DAG levels, we sequenced the coding and upstream regions of *ypfP* and the coding region of *ltaA* in the resistant mutants. In mutant #7, a C-to-T substitution at nucleotide position 88 of the *ypfP* coding sequence resulted in a leucine-to-phenylalanine substitution at position 30 of YpfP (L30F) (**Fig. 5E**). In mutant #9, a G-to-T substitution was identified 8 nucleotides upstream of the *ypfP* start codon (**Fig. 5E**). No mutations were detected in the sequenced regions of *ypfP* in the remaining six mutants or in the coding region of *ltaA* in any of the eight mutants. To explore the genetic basis of the increased Glc₂DAG levels in the remaining six mutants, we performed whole-genome sequencing of these mutants. Mutations were identified in genes previously implicated in DAP resistance, including *cls* (9), *rpoB*, *rpoC* (29), and *dltA* (30), as well as in genes not previously associated with DAP resistance (**Table 1**). Taken together, these results suggest that experimental evolution in the presence of DAP selects for resistant mutants with increased Glc₂DAG levels. Mutations in the coding or upstream region of *ypfP* may contribute to the increased Glc₂DAG levels in a subset of these mutants, whereas other genetic alterations may account for the increased Glc₂DAG levels in the remaining mutants.

**TABLE 1.** **Genetic mutations identified by whole-genome sequencing of DAP-resistant mutants lacking mutations in the sequenced regions of *ypfP* and *ltaA***

| **Mutant** | **Gene or locus tag** | **Nucleotide substitution** | **Amino acid substitution** | **Predicted protein function** |
|---|---|---|---|---|
| 2 | *cap8E* | G>A | G14R | type 8 capsular polysaccharide synthesis protein Cap8E |
| 2 | KMZ21_01470 | C>T | E521K | BglG family transcription antiterminator |
| 2 | *metE* | C>T | S390N | 5-methyltetrahydropteroyltriglutamate--homocysteine S-methyltransferase |
| 2 | *ftsH* | G>A | G519S | ATP-dependent zinc metalloprotease FtsH |
| 2 | *thiD* | C>T | V255I | bifunctional hydroxymethylpyrimidine kinase/phosphomethylpyrimidine kinase |
| 2 | KMZ21_03610 | C>T | S45L | undecaprenyl/decaprenyl-phosphate alpha-N-acetylglucosaminyl 1-phosphate transferase |
| 2 | *purS* | G>A | E53K | phosphoribosylformylglycinamidine synthase subunit PurS |
| 2 | *cspA* | G>A | Q3* (nonsense) | cold shock protein CspA |
| 2 | KMZ21_07075 | G>A | D491N | glucose-6-phosphate dehydrogenase |
| 2 | KMZ21_08255 | G>A | A193V | UDP-N-acetylmuramate--L-alanine ligase |
| 2 | KMZ21_08865 | G>A | R18C | helix-turn-helix transcriptional regulator |
| 2, 3, 8, 10, 11, 12 | KMZ21_01310 | A>T | Q166L | TIGR01741 family protein |
| 2, 3, 8, 10, 11, 12 | KMZ21_03750 | T>C | Y167H | phosphoglycerate kinase |
| 2, 3, 8, 10, 11, 12 | KMZ21_08245 | T>C | I232V | hypothetical protein |
| 2, 8, 11, 12 | *clfA* | C>A | A794E | MSCRAMM family adhesin clumping factor ClfA |
| 3 | *cap8D* | G>A | R445K | type 8 capsular polysaccharide synthesis protein Cap8D |
| 3 | *rpoC* | G>A | M724I | DNA-directed RNA polymerase subunit beta' |
| 3 | KMZ21_03220 | A>G | D159G | DUF402 domain-containing protein |
| 3 | KMZ21_06150 | T>A | I116K | hypothetical protein |
| 3 | *menE* | T>A | N237I | o-succinylbenzoate--CoA ligase |
| 3 | *cls* | T>C | F126L | cardiolipin synthase |
| 3 | KMZ21_12490 | G>C | P21A | hypothetical protein |
| 8 | *dnaA* | C>T | H242Y | chromosomal replication initiator protein DnaA |
| 8 | *dnaN* | C>T | S157L | DNA polymerase III subunit beta |
| 8 | KMZ21_01000 | G>A | A125T | galactitol-1-phosphate 5-dehydrogenase |
| 8 | KMZ21_01075 | G>A | E141K | glucose PTS transporter subunit IIA |
| 8 | *lpl9* | G>A | G122R | tandem-type lipoprotein Lpl9 |
| 8 | *rpoB* | G>A | D379N | DNA-directed RNA polymerase subunit beta |
| 8 | KMZ21_02780 | C>T | G183S | FAD-containing oxidoreductase |
| 8 | KMZ21_02955 | C>T | D276N | DMT family transporter |
| 8 | KMZ21_03315 | G>A | G192R | anion permease |
| 8 | KMZ21_03450 | C>T | S32L | allophanate hydrolase subunit 1 |
| 8 | *dltA* | G>A | A10T | D-alanine--poly(phosphoribitol) ligase subunit DltA |
| 8 | *fmtA* | C>G | T322R | teichoic acid D-Ala esterase FmtA |
| 8 | *qoxC* | C>A | E56D | cytochrome aa3 quinol oxidase subunit III |
| 8 | *purL* | G>A | V710I | phosphoribosylformylglycinamidine synthase subunit PurL |
| 8 | KMZ21_04915 | C>T | A271V | alpha-ketoacid dehydrogenase subunit beta |
| 8 | KMZ21_05790 | C>T | L144F | DNA polymerase III subunit alpha |
| 8 | *ebh* | G>A | P8900S | hyperosmolarity resistance protein Ebh |
| 8 | *lpdA* | A>G | L102S | dihydrolipoyl dehydrogenase |
| 8 | KMZ21_09195 | G>A | V146I | low molecular weight phosphotyrosine protein phosphatase |
| 8 | *purB* | G>A | R310C | adenylosuccinate lyase |
| 8 | KMZ21_09600 | C>T | Q55* (nonsense) | nitroreductase family protein |
| 8 | *ilvA* | G>A | G385D | threonine ammonia-lyase IlvA |
| 8 | KMZ21_09870 | C>T | T29I | sensor histidine kinase KdpD |
| 8 | *csoR* | G>A | T2I | copper-sensing transcriptional repressor CsoR |
| 8 | *czrB* | C>T | H3Y | CDF family zinc efflux transporter CzrB |
| 8 | KMZ21_10250 | C>T | Q471* (nonsense) | PTS mannitol transporter subunit IICB |
| 8 | *sbi* | G>A | V138I | immunoglobulin-binding protein Sbi |
| 8 | KMZ21_12555 | C>T | V257M | NAD(P)-binding domain-containing protein |
| 8 | *asp2* | C>T | E280K | accessory Sec system protein Asp2 |
| 10, 11, 12 | *dnaA* | C>T | P408S | chromosomal replication initiator protein DnaA |
| 10, 11, 12 | *dnaN* | C>T | P204L | DNA polymerase III subunit beta |
| 10, 11, 12 | *cstA* | C>T | P273L | persulfide response sulfurtransferase CstA |
| 10, 11, 12 | KMZ21_00240 | C>T | S23L | phosphatidylinositol-specific phospholipase C |
| 10, 11, 12 | *sbnD* | G>A | S167N | staphyloferrin B export MFS transporter |
| 10, 11, 12 | KMZ21_00770 | C>T | S210L | ABC transporter permease |
| 10, 11, 12 | KMZ21_00985 | A>T | I81F | PTS galactitol transporter subunit IIC |
| 10, 11, 12 | KMZ21_01020 | G>A | D145N | CDP-glycerol--glycerophosphate glycerophosphotransferase |
| 10, 11, 12 | KMZ21_01945 | C>T | A402V | YbcC family protein |
| 10, 11, 12 | *gltB* | G>A | R257Q | glutamate synthase large subunit |
| 10, 11, 12 | KMZ21_02690 | C>T | P126L | thiolase family protein |
| 10, 11, 12 | KMZ21_02860 | G>T | G187V | DUF443 domain-containing protein |
| 10, 11, 12 | KMZ21_03100 | C>T | T187I | iron ABC transporter permease |
| 10, 11, 12 | *mgrA* | G>A | S113F | HTH-type transcriptional regulator MgrA |
| 10, 11, 12 | KMZ21_04535 | G>A | D187N | bifunctional metallophosphatase/5'-nucleotidase |
| 10, 11, 12 | KMZ21_04935 | T>C | S122P | helix-turn-helix transcriptional regulator |
| 10, 11, 12 | *trxA* | G>A | D101N | thioredoxin |
| 10, 11, 12 | *smc* | C>T | T42I | chromosome segregation protein SMC |
| 10, 11, 12 | KMZ21_07540 | A>T | F81L | YqeG family HAD IIIA-type phosphatase |
| 10, 11, 12 | *mnmA* | C>T | D54N | tRNA 2-thiouridine(34) synthase MnmA |
| 10, 11, 12 | KMZ21_07720 | C>T | G68R | bifunctional (p)ppGpp synthetase/guanosine-3',5'-bis(diphosphate) 3'-pyrophosphohydrolase |
| 10, 11, 12 | *obgE* | G>A | L422F | GTPase ObgE |
| 10, 11, 12 | *ald* | C>T | G87R | alanine dehydrogenase |
| 10, 11, 12 | *arsC* | G>A | A29T | arsenate reductase (thioredoxin) |
| 10, 11, 12 | KMZ21_09110 | G>A | A327T | aromatic acid exporter family protein |
| 10, 11, 12 | KMZ21_10355 | G>A | P164L | P-loop NTPase |
| 10, 11, 12 | KMZ21_10645 | G>A | P143S | energy-coupling factor transporter ATPase |
| 10, 11, 12 | *mobB* | G>A | S90F | molybdopterin-guanine dinucleotide biosynthesis protein B |
| 10, 11, 12 | KMZ21_11305 | C>T | D191N | alpha/beta hydrolase |
| 10, 11, 12 | KMZ21_11705 | G>A | S72L | pyridoxal phosphate-dependent aminotransferase family protein |
| 10, 11, 12 | *cntA* | C>T | D249N | staphylopine-dependent metal ABC transporter substrate-binding protein CntA |
| 10, 11, 12 | KMZ21_12130 | C>T | E8K | MerR family transcriptional regulator |
| 10, 11, 12 | *budA* | C>T | D36N | acetolactate decarboxylase |
| 10, 11, 12 | *arcA* | C>T | R22H | arginine deiminase |
| 10, 11, 12 | KMZ21_13125 | C>T | S25N | SMP-30/gluconolactonase/LRE family protein |

### YpfP/LtaA-mediated DAP resistance can coexist with MprF-mediated resistance

We examined whether the YpfP/LtaA-mediated DAP resistance pathway can coexist with the established MprF-mediated resistance pathway and further enhance DAP resistance. We overexpressed YpfP/LtaA, MprF, or all three proteins and compared colony-forming ability in the presence of DAP. Both the strain co-overexpressing YpfP and LtaA and the strain overexpressing MprF exhibited increased colony-forming ability in the presence of DAP compared with the empty-vector control strain. Furthermore, the strain co-overexpressing YpfP, LtaA, and MprF tended to exhibit greater colony-forming ability in the presence of DAP than strains overexpressing either YpfP/LtaA or MprF alone (**Fig. 6**). These results suggest that the YpfP/LtaA-mediated DAP resistance pathway can coexist with the established MprF-mediated resistance pathway and contribute to enhanced DAP resistance.

**FIG 6.**
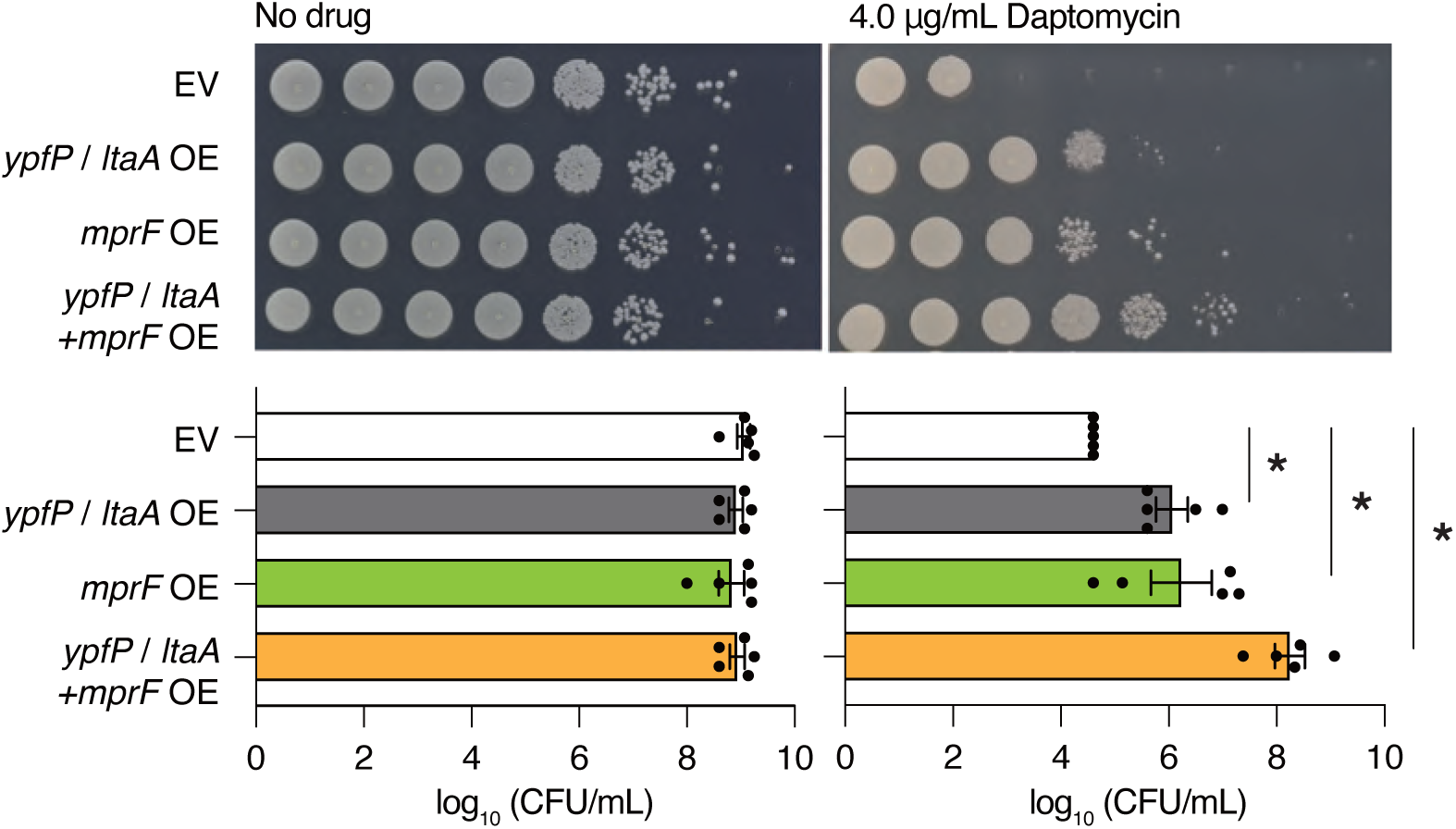
Effects of combined overexpression of MprF, YpfP, and LtaA on DAP susceptibility. *S. aureus* RN4220 strains harboring the empty vector (EV) or overexpressing *mprF* (*mprF* OE), both *ypfP* and *ltaA* (*ypfP*/*ltaA* OE), or all three genes (*ypfP*/*ltaA* + *mprF* OE) were constructed. Overnight cultures of each strain were serially diluted 10-fold and spotted onto LB agar plates with or without 4.0 µg/mL DAP. The plates were photographed after overnight incubation at 37°C (upper panels). CFU per milliliter were calculated from the number of colonies formed and are presented as log₁₀(CFU/mL). Data are presented as means ± SEs from five independent experiments (lower panels). Statistical significance was assessed by one-way ANOVA followed by Dunnett’s multiple-comparison test with the EV strain as the control. *, *P* < 0.05.

## DISCUSSION

In this study, we demonstrated that co-overexpression of YpfP and LtaA, which are involved in the synthesis and membrane distribution of the glycolipid diglucosyldiacylglycerol (Glc₂DAG), enhances daptomycin (DAP) resistance in *Staphylococcus aureus*. This effect was observed in multiple *S. aureus* strains and was not accompanied by detectable changes in susceptibility to the other antimicrobial agents tested (**Fig. S2**), major membrane phospholipid levels (**Fig. 2B and C**), or cytochrome c binding (**Fig. S3**). The enhancement of DAP resistance did not require lipoteichoic acid (LTA) synthesis (**Fig. 3**). Liposomes reconstituted from lipids extracted from cells co-overexpressing YpfP and LtaA exhibited reduced DAP-induced membrane permeabilization (**Fig. 4**). Furthermore, DAP-resistant mutants selected from a Δ*mprF* strain exhibited increased Glc₂DAG levels (**Fig. 5B**). Collectively, these findings suggest that regulation of Glc₂DAG accumulation and membrane distribution represents a distinct pathway contributing to DAP resistance in *S. aureus*.

Notably, overexpression of YpfP alone in *S. aureus* increased Glc₂DAG levels without significantly enhancing DAP resistance, suggesting that an increase in total Glc₂DAG levels alone may be insufficient and that LtaA-mediated translocation of Glc₂DAG to the outer leaflet of the cytoplasmic membrane may be important. Because DAP acts on the cytoplasmic membrane from the extracellular side in a Ca²⁺-dependent manner (5), Glc₂DAG in the outer leaflet may influence DAP–membrane interactions. Glc₂DAG is a neutral glycolipid with a relatively large hydrophilic headgroup consisting of two glucose residues and a cylindrical molecular geometry that favors bilayer formation (31). An increase in the number of sugar residues in glycolipid headgroups has been reported to decrease lipid acyl chain order in membranes of other bacteria (32). Thus, accumulation of Glc₂DAG in the outer leaflet may alter the steric environment of the membrane surface, lipid packing, or membrane fluidity. These changes may interfere with DAP insertion into the membrane, alter the local distribution of PG, or affect the assembly of DAP molecules within the membrane, thereby reducing its membrane-disrupting activity (**Fig. 7**).

**FIG 7.**
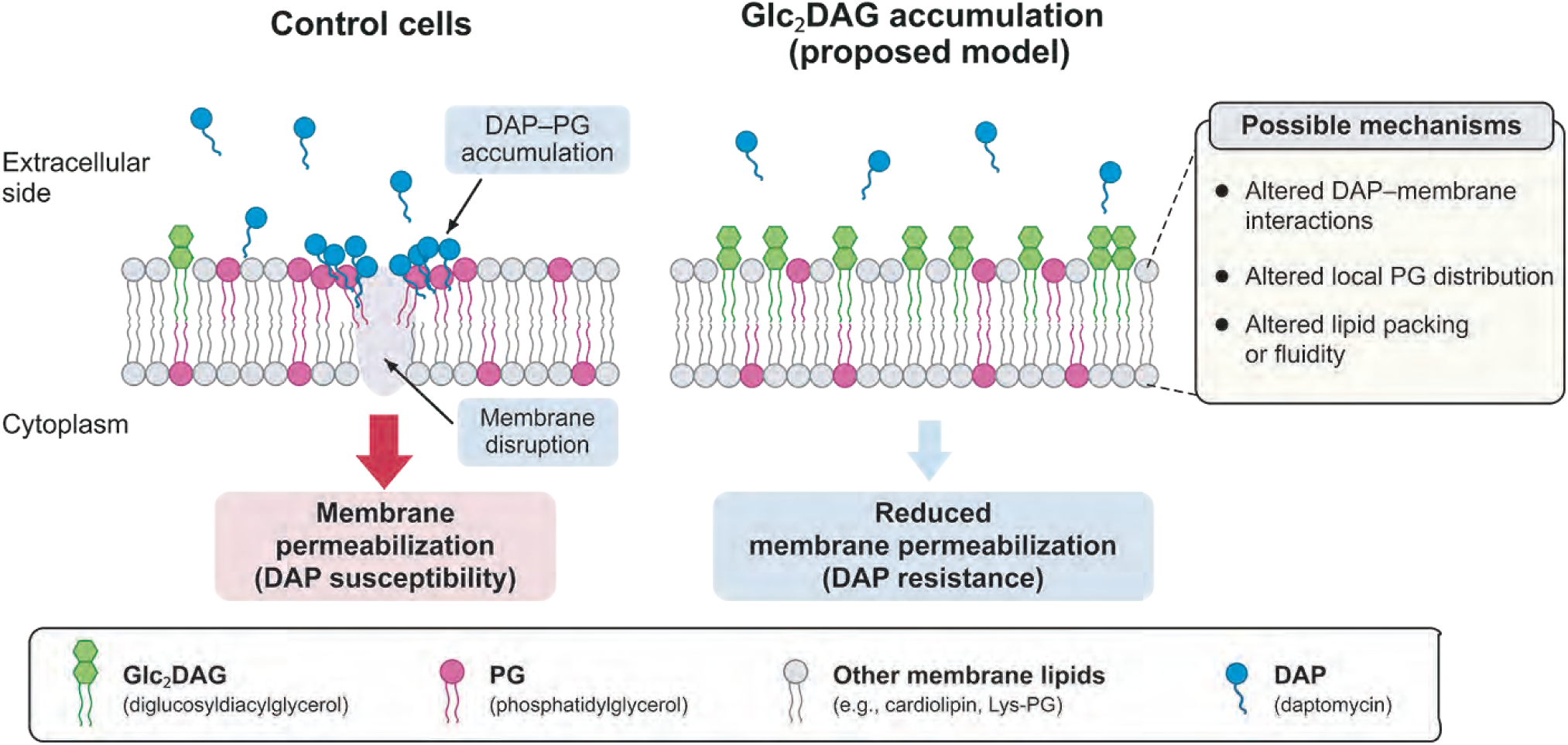
Proposed model for the mechanism of DAP resistance mediated by increased Glc₂DAG levels in *S. aureus*. Schematic representation of the mechanism by which co-overexpression of YpfP and LtaA enhances DAP resistance. Glc₂DAG synthesized by YpfP is translocated to the outer leaflet of the cytoplasmic membrane by LtaA. Increased Glc₂DAG levels in the outer leaflet are proposed to reduce DAP-induced membrane permeabilization, thereby contributing to enhanced DAP resistance. The direct causal relationship between Glc₂DAG accumulation in the outer leaflet and reduced DAP-induced membrane permeabilization remains to be established. Membrane disruption is depicted schematically and does not imply the formation of a defined membrane pore.

Many previously reported mechanisms of DAP resistance in *S. aureus* involve alterations in membrane phospholipid composition or cell surface properties. One well-characterized mechanism involves alterations in the synthesis and membrane distribution of lysyl-phosphatidylglycerol (Lys-PG) caused by gain-of-function mutations in *mprF* (13). Mutations in genes involved in phospholipid metabolism, such as *pgsA* and *cls*, also affect DAP susceptibility through alterations in membrane lipid composition (9). However, certain MprF variants confer DAP resistance without detectable changes in Lys-PG levels or cell surface charge (13). DAP has been reported to interact preferentially with fluid membrane microdomains (8), suggesting that local membrane properties, rather than overall lipid composition alone, influence its activity. Similarly, in our study, enhanced DAP resistance was not accompanied by significant changes in the levels of major membrane phospholipids. Glc₂DAG may therefore contribute to DAP resistance by altering local membrane properties without substantially altering overall phospholipid composition.

Co-overexpression of YpfP and LtaA or overexpression of MprF enhanced DAP resistance, and simultaneous overexpression of all three proteins tended to further enhance resistance (**Fig. 6**). These findings suggest that the YpfP/LtaA-mediated resistance pathway can coexist with the established MprF-mediated pathway. Whether these pathways act independently or interact through changes in membrane lipid composition or distribution remains to be determined.

DAP-induced calcein leakage was markedly reduced in liposomes reconstituted from total lipids extracted from cells co-overexpressing YpfP and LtaA (**Fig. 4**). Because these liposomes lack cell wall components and membrane proteins, this finding demonstrates that alterations in membrane lipid composition are sufficient to reduce DAP-induced membrane permeabilization in a reconstituted membrane system. Recent studies have reported that DAP depolarizes the cytoplasmic membrane and induces lysis without forming large membrane pores in live cells of *B. subtilis* and *S. aureus* (33) and interferes with cell envelope synthesis by disrupting fluid membrane microdomains (8). These observations are consistent with our proposed model in which Glc₂DAG accumulation alters local membrane properties and thereby reduces DAP activity. However, our liposome assay does not fully reproduce the membrane environment of living bacterial cells, and the molecular mechanism by which increased Glc₂DAG levels reduce DAP activity remains unclear. Furthermore, the native asymmetric distribution of membrane lipids is unlikely to be preserved during liposome reconstitution. Thus, our liposome experiments do not directly address the importance of Glc₂DAG localization to the outer leaflet. Future studies using liposomes with defined lipid compositions and controlled Glc₂DAG distribution between the two leaflets would help clarify these issues.

Glc₂DAG serves as a membrane anchor for LTA. Coe et al. previously identified *ltaA* as a genetic determinant of survival during DAP exposure through transposon sequencing analysis of multiple *S. aureus* strains and demonstrated that deletion of *ltaA* increases DAP susceptibility (22). They also found that transposon insertions carrying an outward-facing promoter upstream of *ypfP* were enriched during DAP exposure. Because *ypfP* lies immediately upstream of *ltaA* within a single operon, it remained unclear whether maintenance of *ltaA* expression alone accounted for this enrichment or whether maintenance of *ypfP* expression also contributed to fitness in the presence of DAP (22). Consistent with the possibility that both proteins contribute to DAP resistance, we found that co-overexpression of YpfP and LtaA markedly enhanced DAP resistance, whereas overexpression of either protein alone had little or no effect. Although Coe et al. proposed that the protective effect of this pathway involves Glc₂DAG-anchored LTA, we found that overexpression of YpfP and/or LtaA reduced LTA levels and that co-overexpression of both proteins enhanced DAP resistance even in a mutant lacking the LTA synthase LtaS. These findings indicate that YpfP and LtaA can enhance DAP resistance independently of LTA synthesis.

To explore MprF-independent mechanisms of DAP resistance, we subjected a Δ*mprF* strain to serial passaging in the presence of DAP with repeated rounds of chemical mutagenesis. Increased Glc₂DAG levels were observed in eight DAP-resistant mutants, indicating that Glc₂DAG accumulation can arise under DAP selection rather than being restricted to artificial overexpression systems. The positive correlation between Glc₂DAG levels and colony-forming ability on DAP-containing agar further supports this association. Mutant #7 carried an L30F substitution in YpfP, which may affect its enzymatic activity or stability, whereas mutant #9 carried a G-to-T substitution 8 nucleotides upstream of the *ypfP* start codon, which may affect its translational efficiency. The absence of mutations in the sequenced regions of *ypfP* in the remaining six mutants suggests that Glc₂DAG accumulation may arise through multiple genetic pathways. Whole-genome sequencing of these six mutants revealed mutations in genes previously implicated in DAP resistance, including *cls* (9), *rpoB* and *rpoC* (29), and *dltA* (30), suggesting that previously described resistance mechanisms may also contribute to resistance in these mutants. Because mutations in *rpoB* and *rpoC* can alter global transcription, these mutations may indirectly affect Glc₂DAG metabolism by altering the expression of *ypfP*, *ltaA*, or other genes involved in glycolipid metabolism. Mutations were also identified in genes not previously linked to DAP resistance, some of which may represent previously unrecognized determinants of Glc₂DAG accumulation. Several mutations were shared among the resistant mutants (**Table 1**). These shared mutations may have been present before the establishment of separate lineages and therefore do not necessarily represent independent genetic events during DAP selection. Potential mechanisms underlying increased Glc₂DAG levels include alterations in the supply of diacylglycerol (DAG) or UDP-glucose, changes in *ypfP* expression, and altered glycolipid turnover. Whether the identified mutations contribute to DAP resistance through Glc₂DAG accumulation or through mechanisms independent of Glc₂DAG metabolism remains to be determined.

Notably, despite the importance of LtaA co-overexpression in enhancing DAP resistance in our overexpression experiments, no mutations in the coding region of *ltaA* were detected in any of the resistant mutants. Endogenous LtaA may be sufficient to promote Glc₂DAG accumulation in the outer leaflet as total Glc₂DAG levels increase. Alternatively, mutations in other genes may affect the expression or activity of LtaA or the balance between Glc₂DAG synthesis, translocation, and utilization. Thus, the positive correlation between total Glc₂DAG levels and colony-forming ability on DAP-containing agar is compatible with the proposed role of Glc₂DAG accumulation in the outer leaflet, although other mechanisms may also contribute to resistance in these mutants.

We previously reported that overexpression of the Glc₂DAG synthase UgtP confers DAP resistance in *B. subtilis* (21). This resistance phenotype was accompanied by increased Glc₂DAG levels and decreased PG levels. In contrast, co-overexpression of YpfP and LtaA enhanced DAP resistance in *S. aureus* without significantly altering PG levels. Differences in basal membrane lipid composition, substrate availability, glycolipid distribution, or the metabolic relationship between glycolipid and LTA synthesis may account for the different effects on PG levels. The membrane distribution of Glc₂DAG may also contribute to DAP resistance in *B. subtilis*. Comparative studies of glycolipid synthesis and transport in these two species may therefore provide further insight into the role of glycolipids in DAP resistance.

Several questions remain to be addressed. Direct measurements of Glc₂DAG distribution between membrane leaflets are needed to evaluate the proposed resistance model. Furthermore, because the resistant mutants obtained through EMS mutagenesis harbor multiple mutations, reconstruction of individual mutations at their native chromosomal loci is necessary to establish causal relationships among genetic alterations, Glc₂DAG accumulation, and DAP resistance. Determining the prevalence and contribution of this resistance pathway in clinical isolates will also be important.

In conclusion, our findings expand the range of known lipid determinants of DAP resistance beyond phospholipid metabolism and highlight the potential importance of glycolipid accumulation (**Fig. 7**). Further elucidation of the glycolipid metabolic pathway involving YpfP and LtaA may provide a basis for developing therapeutic strategies that target mechanisms distinct from established DAP resistance pathways.

## Materials and Methods

### Strains and culture conditions

The *S. aureus* strains RN4220, NCTC8325-4, Newman, and FPR3757 and their derivatives were used in this study. *S. aureus* strains were cultured aerobically at 37°C on LB agar or in LB broth. The Δ*ltaS* mutant and its derivatives were cultured at 30°C in LB medium containing 7.5% (wt/vol) NaCl and 25 µg/mL chloramphenicol. The Δ*mprF* mutant was cultured in LB medium containing 25 µg/mL chloramphenicol. Strains harboring pHY300 or its derivatives were maintained in LB medium containing 5 µg/mL tetracycline. Strains harboring pHY300C or its derivatives were maintained in LB medium containing 25 µg/mL chloramphenicol. All strains and plasmids used in this study are listed in **Table 2**.

**TABLE 2.**
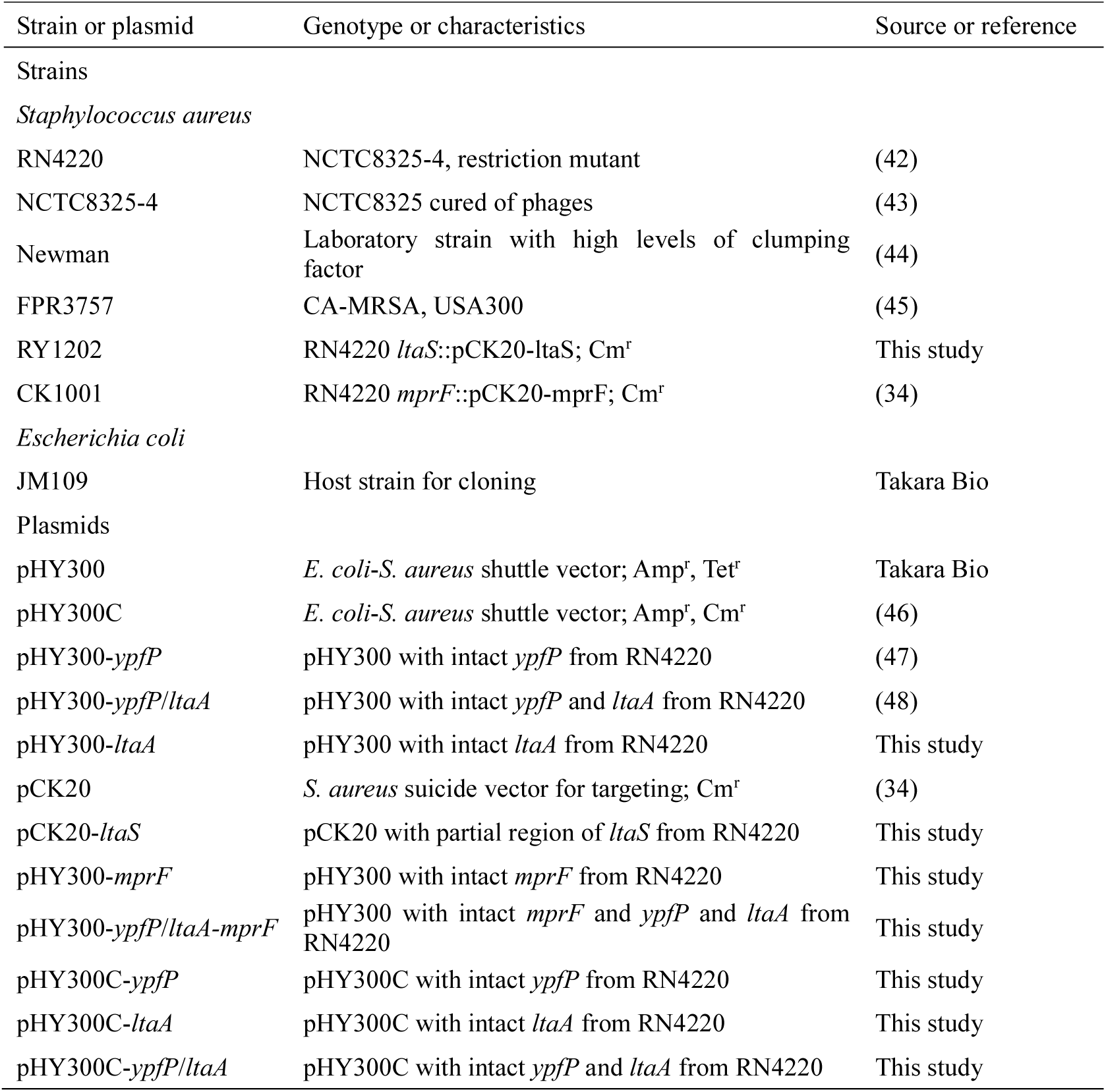
List of bacterial strains and plasmids used.

| Strain or plasmid | Genotype or characteristics | Source or reference |
|---|---|---|
| Strains |  |  |
| *Staphylococcus aureus* |  |  |
| RN4220 | NCTC8325-4, restriction mutant | (42) |
| NCTC8325-4 | NCTC8325 cured of phages | (43) |
| Newman | Laboratory strain with high levels of clumping factor | (44) |
| FPR3757 | CA-MRSA, USA300 | (45) |
| RY1202 | RN4220 *ltaS*::pCK20-ltaS; Cm<sup>r</sup> | This study |
| CK1001 | RN4220 *mprF*::pCK20-mprF; Cm<sup>r</sup> | (34) |
| *Escherichia coli* |  |  |
| JM109 | Host strain for cloning | Takara Bio |
| Plasmids |  |  |
| pHY300 | *E. coli*-*S. aureus* shuttle vector; Amp<sup>r</sup>, Tet<sup>r</sup> | Takara Bio |
| pHY300C | *E. coli*-*S. aureus* shuttle vector; Amp<sup>r</sup>, Cm<sup>r</sup> | (46) |
| pHY300-*ypfP* | pHY300 with intact *ypfP* from RN4220 | (47) |
| pHY300-*ypfP*/*ltaA* | pHY300 with intact *ypfP* and *ltaA* from RN4220 | (48) |
| pHY300-*ltaA* | pHY300 with intact *ltaA* from RN4220 | This study |
| pCK20 | *S. aureus* suicide vector for targeting; Cm<sup>r</sup> | (34) |
| pCK20-*ltaS* | pCK20 with partial region of *ltaS* from RN4220 | This study |
| pHY300-*mprF* | pHY300 with intact *mprF* from RN4220 | This study |
| pHY300-*ypfP*/*ltaA-mprF* | pHY300 with intact *mprF* and *ypfP* and *ltaA* from RN4220 | This study |
| pHY300C-*ypfP* | pHY300C with intact *ypfP* from RN4220 | This study |
| pHY300C-*ltaA* | pHY300C with intact *ltaA* from RN4220 | This study |
| pHY300C-*ypfP*/*ltaA* | pHY300C with intact *ypfP* and *ltaA* from RN4220 | This study |

### Genetic manipulations

To construct a plasmid for overexpression of LtaA, the *ypfP* sequence was removed from pHY300-*ypfP*/*ltaA* by PCR. The resulting plasmid was introduced into *S. aureus* RN4220, and its sequence was verified by Sanger sequencing.

To construct a plasmid for overexpression of MprF, a DNA fragment containing *mprF* was amplified by PCR using genomic DNA from the wild-type strain as the template and the oligonucleotide primers listed in **Table 3**. The amplified fragment was cloned into pHY300 to generate pHY300-*mprF*. The resulting plasmid was introduced into the wild-type RN4220 strain.

**TABLE 3.**
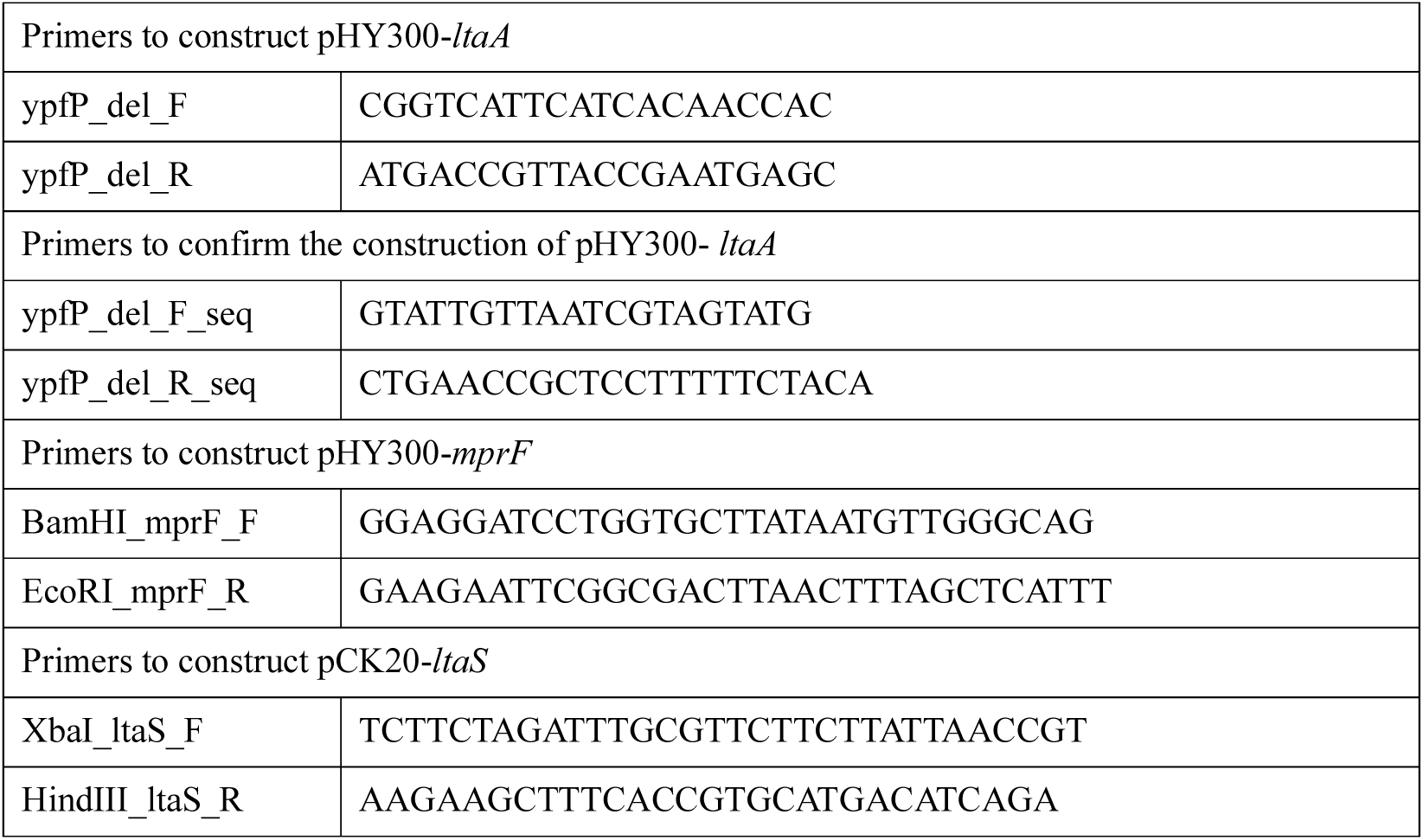
Oligonucleotide primers used in this study.

To construct a plasmid for simultaneous overexpression of YpfP, LtaA, and MprF, a DNA fragment containing *mprF* was cloned into pHY300-*ypfP*/*ltaA*, generating pHY300-*ypfP*/*ltaA*-*mprF*.

The resulting plasmid was introduced into the wild-type RN4220 strain.

The *ltaS* disruption mutant (hereafter referred to as Δ*ltaS*) was generated by integration of pCK20 into the internal region of *ltaS* through single-crossover homologous recombination (34). Chromosomal integration of the plasmid was confirmed by PCR. For overexpression of YpfP and/or LtaA in the Δ*ltaS* background, pHY300-*ypfP*, pHY300-*ltaA*, and pHY300-*ypfP*/*ltaA* were introduced into the Δ*ltaS* mutant.

### Evaluation of antibiotic resistance

Antibiotic resistance was evaluated using a spot assay on LB agar plates containing antibiotics. Antibiotic-containing LB agar plates were prepared by mixing autoclaved LB agar with antibiotic solutions and pouring the mixture into petri dishes. Overnight cultures of *S. aureus* were serially diluted 10-fold in 96-well microplates, and 5-µL aliquots of each dilution were spotted onto LB agar plates with or without antibiotics. After overnight incubation at 37°C unless otherwise indicated, colonies were photographed using a digital camera. Colony-forming ability (CFU/mL) was determined as previously described (35), including the treatment of values below the detection limit. Minimum inhibitory concentrations (MICs) were determined as previously described (35).

### Lipid extraction and TLC

An overnight culture (1 mL) of *S. aureus* was inoculated into 100 mL of LB broth and cultured aerobically overnight at 37°C. A 40-mL aliquot of the culture was centrifuged at 10,400 × *g* for 10 min at 4°C. The cell pellet was resuspended in 1 mL of Milli-Q water, and lipids were extracted using the Bligh and Dyer method (36). The lipid fraction was dried using a centrifugal evaporator, and the lipids were dissolved in 200 µL of chloroform. The samples were spotted onto silica gel 60 thin-layer chromatography (TLC) plates (Merck), which were developed with chloroform-methanol-water (65:25:4, vol/vol/vol). Glycolipids were visualized by spraying the plates with a staining reagent consisting of 10.5 mL of 15% 1-naphthol in ethanol, 6.5 mL of sulfuric acid, and 4 mL of water, followed by heating at 110°C.

For phospholipid analysis, 1 mL of an overnight culture was inoculated into 500 mL of LB broth and cultured overnight at 37°C. Lipids were extracted from the entire 500-mL culture as described above. The extracted lipids were dissolved in chloroform-methanol (1:1, vol/vol) and spotted onto silica gel 60 TLC plates (Merck), which were developed with chloroform-methanol-acetic acid-water (80:15:12:4, vol/vol/vol/vol). Phospholipids were visualized using molybdenum blue spray reagent (Merck). For both glycolipid and phospholipid analyses, lipid loading onto TLC plates was normalized to the volume of bacterial culture used for lipid extraction. The intensities of the lipid spots on the TLC plates were quantified using ImageJ. For both glycolipid and phospholipid analyses, lipid loading onto TLC plates was normalized to the volume of bacterial culture used for lipid extraction. The OD₆₀₀ values of the cultures at the time of lipid extraction were comparable among the strains examined.

### Experimental evolution of daptomycin-resistant *S. aureus* strains

The Δ*mprF* mutant was subjected to serial passaging in the presence of DAP with repeated rounds of ethyl methanesulfonate (EMS) mutagenesis. Following the initial EMS treatment, the bacterial culture was divided into 12 lineages, which were subsequently passaged independently under DAP selection. EMS mutagenesis was performed two or three times during the early passages. Recovery cultures were established when bacterial growth declined during serial passaging. After 15 to 18 passages, cultures from eight lineages exhibited DAP MICs of at least 6 µg/mL. Individual colonies were isolated from these cultures, and the resulting isolates exhibited DAP MICs of at least 4 µg/mL, representing at least a twofold increase relative to that of the parental Δ*mprF* strain (2 µg/mL). The *ypfP* coding and upstream regions and the *ltaA* coding region of the resistant mutants were amplified by PCR and analyzed by Sanger sequencing.

### Whole-genome sequencing

Genomic DNA was extracted from overnight cultures of six DAP-resistant mutants derived from the Δ*mprF* strain using the QIAamp DNA Blood Mini Kit (Qiagen). Library preparation and sequencing were performed by Genome Lead Co., Ltd. (Kagawa, Japan) using the DNBSEQ platform, generating 150-bp paired-end reads with an estimated mean sequencing depth of approximately 300-fold. Sequencing reads were analyzed using breseq (version 0.40.2) (37) in consensus mode, with the complete genome sequence of *S. aureus* RN4220 (GenBank accession no. CP076105.1) (38) as the reference. Reads were downsampled to a maximum coverage of 100-fold. Mutations were annotated using the breseq pipeline, and mutation profiles were compared among the six mutants using gdtools COMPARE. Three mutations shared by all six mutants (KMZ21_01310, Q166L; KMZ21_03750, Y167H; and KMZ21_08245, I232V) may represent pre-existing differences between the parental strain and the reference genome. For completeness, these shared mutations are also included in **Table 1**. Locus tags with the prefix KMZ21_ correspond to identifiers assigned by the NCBI Prokaryotic Genome Annotation Pipeline (PGAP) to the RN4220 genome (38) and are used for genes without assigned gene symbols.

### Cytochrome c binding assay

The cytochrome c binding assay was performed as previously described (39). Overnight cultures of *S. aureus* were centrifuged at 2,500 × *g* for 10 min. The cell pellets were washed twice with buffer containing 20 mM 3-(N-morpholino)propanesulfonic acid (MOPS), 5 mM sodium citrate, and 1 mM EDTA (pH 7.0). The cells were resuspended in the same buffer, and the OD₆₀₀ was adjusted to 7.

Cytochrome c was then added to the cell suspensions at a final concentration of 0.5 mg/mL, followed by incubation at 37°C for 15 min. The cells were pelleted by centrifugation, and the OD₅₃₀ of the supernatants was measured. The concentration of unbound cytochrome c in each supernatant was determined using a standard curve. The amount of cytochrome c bound to the cells was calculated by subtracting the amount of unbound cytochrome c from the total amount added.

### Detection of LTA

LTA levels were determined as previously described (40), with minor modifications. Equal volumes of overnight cultures of *S. aureus* were centrifuged, and the cell pellets were resuspended in Tris-EDTA buffer. After treatment with lysostaphin at 37°C for 30 min, 3× SDS sample buffer was added, and the samples were boiled for 30 min. Following centrifugation, 3× SDS sample buffer was added to the supernatants, which were then boiled for 10 min. The samples were separated by electrophoresis on 15% SDS-polyacrylamide gels and transferred onto nitrocellulose membranes (Bio-Rad). The membranes were blocked with 5% (wt/vol) skim milk and incubated with an anti-LTA antibody (Hycult Biotech) at a dilution of 1:2,000 for 1 h. After three washes with phosphate-buffered saline (PBS), the membranes were incubated with a horseradish peroxidase (HRP)-conjugated anti-mouse IgG antibody (Promega) for 1 h. After three additional washes with PBS, the membranes were treated with Western Lightning Plus-ECL (PerkinElmer), and chemiluminescent signals were detected using an iBright 1500 Imaging System (Thermo Fisher Scientific). The intensities of the LTA immunoblot signals were quantified using ImageJ. Relative LTA levels were calculated by setting the value for the empty-vector control strain to 1.

### Preparation of calcein-loaded liposomes

Bacterial cells were harvested from 1 L of an overnight culture of *S. aureus* by centrifugation, and total lipids were extracted using the Bligh and Dyer method (36). Organic solvents were removed using a rotary evaporator, and the extracted lipids were weighed. The total lipids were dissolved in chloroform and dried under a stream of nitrogen gas to form a lipid film. The lipid film was hydrated by vortexing with 5 mM HEPES (pH 7.5) containing 10 mM calcein (41) to obtain a liposome suspension at a lipid concentration of 20 mg/mL. Unencapsulated calcein was removed by two rounds of ultracentrifugation at 440,000 × *g* for 40 min using a benchtop ultracentrifuge (Optima MAX-TL, Beckman Coulter). The resulting liposomes were resuspended in 1 mL of buffer containing 20 mM HEPES, 150 mM NaCl, and 50 mM CaCl₂ (pH 7.5) (41).

### Calcein release assay

The calcein release assay was performed as previously described (4). Calcein leakage from liposomes was monitored using a fluorescence spectrophotometer (F-2700, Hitachi High-Tech). The liposome suspension was transferred to a cuvette, and DAP was added at a final concentration of 40 µg/mL. Fluorescence emission spectra were recorded over a wavelength range of 500 to 570 nm with an excitation wavelength of 490 nm at 0, 5, 10, 15, and 20 min after DAP addition. To determine the fluorescence intensity corresponding to 100% calcein release, liposomes were disrupted by the addition of SDS at a final concentration of 1% (wt/vol), and fluorescence emission spectra were recorded at the same time intervals. The fluorescence intensity at 0 min was subtracted from that at each subsequent time point. The percentage of calcein leakage was calculated by normalizing the fluorescence intensity after DAP addition to that after SDS addition at the corresponding time point.

### Correlation analysis

For correlation analysis between Glc₂DAG levels and colony-forming ability in the presence of DAP, the mean values of each variable obtained from eight independent experiments were used for each strain, with each strain representing a single data point (*n* = 9). Pearson’s correlation coefficient (*r*) was calculated, and the statistical significance of the correlation was assessed using a two-tailed test. The regression line was fitted using the least-squares method.

### Statistical analysis

All statistical analyses were performed using GraphPad Prism (version 10.2.3; GraphPad Software). Quantitative data are presented as means ± standard errors (SEs). Multiple comparisons against a control group were performed using one-way analysis of variance (ANOVA) followed by Dunnett’s multiple-comparison test. The numbers of independent experiments and statistical tests used are indicated in the figure legends. *P* values of less than 0.05 were considered statistically significant.

## ACKNOWLEDGMENTS

This work was supported in part by the Core-Facility Portal (CFPOU) at Okayama University (DGP_509). This study was supported by Japan Society for the Promotion of Science (JSPS) Grants-in-Aid for Scientific Research (Grants 23K24131, 23K06130, 24K01760, 26K02250, 26K23680, 24K21872) and by JST SPRING, Japan Grant Number JPMJSP2126.

